# Concentric and eccentric training do not induce distinct muscle architectural adaptations

**DOI:** 10.64898/2026.12.04.771316

**Authors:** Paolo Tecchio, Brent James Raiteri, Daniel Hahn

## Abstract

Specific strength training modes, such as concentric and eccentric training, are believed to induce distinct muscle-tendon unit (MTU) architectural adaptations. These distinct adaptations are often attributed to contraction type per se. However, previous studies have neither isolated contraction type as an independent variable nor matched MTU loading between concentric and eccentric training. Using a randomized controlled design, we investigated the effects of 8 weeks of concentric versus eccentric strength training on mechanical and architectural adaptations of the human tibialis anterior (TA). Thirteen participants completed unilateral training with both legs, with each leg randomly assigned either to concentric or eccentric contractions, while ten participants served as controls. A novel torque-angle-time matching strategy isolated contraction type at the fascicle level while matching mechanical loading between training modes. We combined dynamometry with 2D and 3D ultrasound to assess joint torque (i.e., isometric strength) and muscle volume and architecture (i.e., fascicle length and pennation angle). Following training, active dorsiflexion torque increased similarly in both groups relative to controls at the most dorsiflexed positions (∼6%, *p*≤0.048). Muscle volume and resting architecture remained similar following training relative to controls (*p*>0.05), although 2D fascicle length changes exhibited substantial variability (≥13 mm) within measurement error. In contrast, 3D ultrasound tractography showed lower overall variability, with pre-to-post fascicle length changes of ≤3.8 mm. Therefore, contraction type did not induce distinct adaptations when mechanical loading was matched both externally and internally, suggesting that mechanical loading drives adaptation. Furthermore, 2D ultrasound appears unreliable for quantifying training-induced architectural adaptations.

**Keypoints:**

- Concentric and eccentric strength training are widely promoted to induce distinct muscle-tendon unit adaptations, potentially via sarcomerogenesis in parallel and in series, respectively.
- Previous studies lacked a control group, failed to isolate contraction type as an independent variable at the fascicle level, and did not match mechanical loading between training modes.
- When contraction type was isolated and both external and internal mechanical loading were matched, 8 weeks of concentric and eccentric training induced similar strength gains in dorsiflexion torque relative to controls.
- Tibialis anterior muscle volume and architecture were similar following both training modes, although 2D ultrasound exhibited greater variability and measurement error than 3D ultrasound tractography.
- These findings indicate that mechanical loading, rather than contraction type *per se*, drives adaptation. Furthermore, 2D ultrasound-based muscle architectural changes must be interpreted with caution.

## Introduction

Strength training is widely used to increase muscle force production and induce structural muscle-tendon unit (MTU) adaptations (Roig *et al*., 2009), to maintain or improve physical function (Lindstedt *et al*., 2002), health (Winett & Carpinelli, 2001), and quality of life. Strength training typically combines lifting and lowering a constant mass, but more specialized modes of training are becoming increasingly utilized to induce ‘distinct’ MTU adaptations. One of these specialized modes is eccentric training, which has been promoted in rehabilitation (LaStayo *et al*., 2003; Lepley *et al*., 2015), injury prevention (Timmins *et al*., 2016; Dyk *et al*., 2019) and athletic performance settings (Douglas *et al*., 2017). Eccentric training is characterized by active muscle lengthening, which according to the force-velocity relation (Katz, 1939), comes with an increased force capacity compared with muscle shortening during concentric training. Consequently, eccentric training allows for greater mechanical loading or when producing a given force, eccentric training also requires less metabolic energy expenditure and less neural drive than concentric training (Bigland & Lippold, 1954). Additionally, concentric and eccentric training modes have been characterized as independent drivers of distinct MTU adaptations (Franchi *et al*., 2014).

An in-depth review of the literature indicates that the distinct MTU adaptations following eccentric training are highly variable, especially regarding architectural adaptations in fascicle length and pennation angle. For example, the magnitudes of fascicle length adaptation following eccentric training vary widely, from up to a 34% increase to a 3% decrease (Figure 1), indicating that eccentric training does not consistently increase resting fascicle lengths. Conversely, fascicle length adaptations following concentric training cluster around zero (−11 to 8%), with a more notable yet variable increase in pennation angle from 6% up to 35% (Figure 1). Accordingly, it appears that concentric and eccentric training *might* induce distinct muscle architectural adaptations. Mechanistically, these distinct architectural adaptations have been hypothesized to reflect different pathways of hypertrophy: specifically, sarcomerogenesis (i.e. sarcomere addition) in parallel following concentric training (Franchi *et al*., 2014) and sarcomerogenesis in series following eccentric training (Lynn & Morgan, 1994).

**Figure 1.**
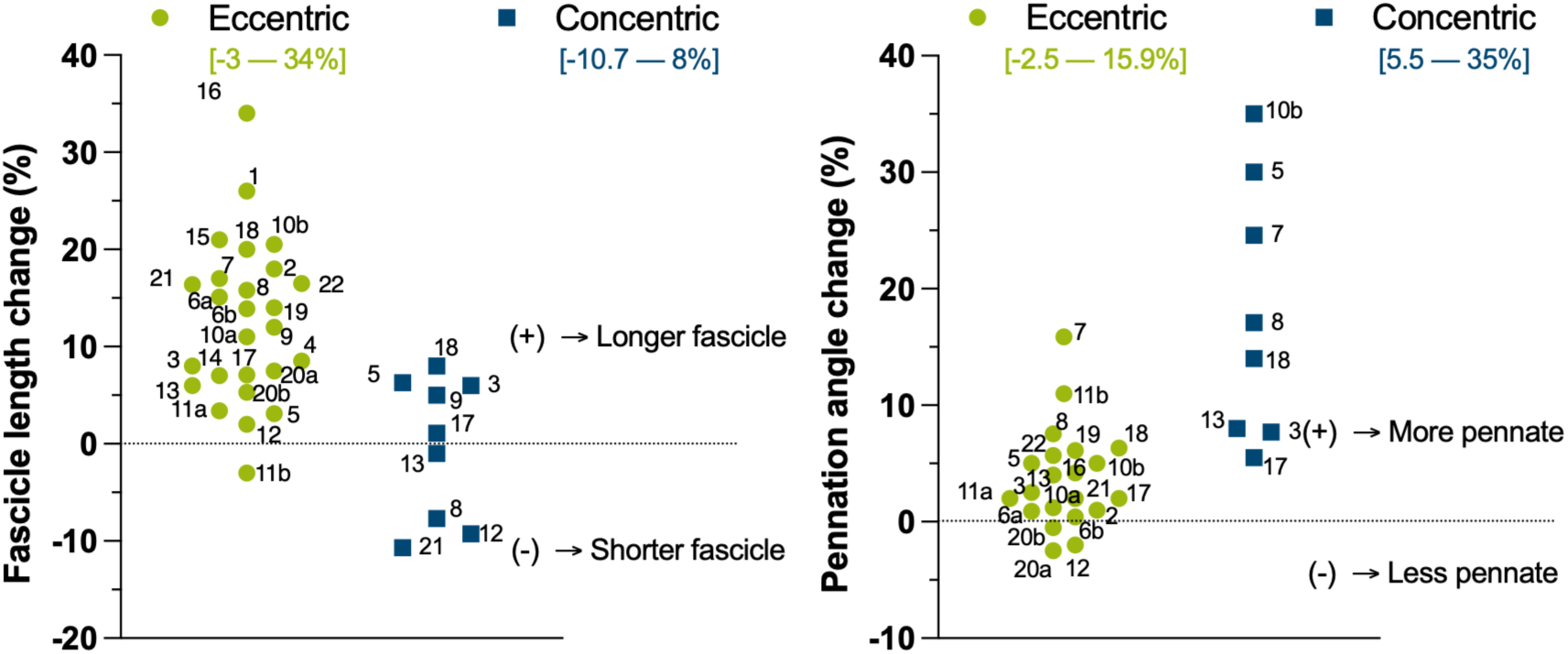
Summary of human in vivo studies on the effect of concentric or eccentric training on muscle architecture, with the left panel showing the effect on fascicle length and the right panel showing the effect on pennation angle. Green dots represent the effect of eccentric training, and blue squares represent the effect of concentric training. For studies that reported proximal and distal effects, an average effect was calculated for the metric. Studies: 1) Andrews et al., 2025; 2) Baroni et al., 2013; 3) Benford et al., 2021; 4) Bizet et al., 2025; 5) Blazevich et al., 2007; 6) Coratella et al., 2015 (a: isomass, b: isokinetic); 7) Duclay et al., 2009; 8) Duhig et al., 2019; 9) Franchi et al., 2014; 10) Geremia et al., 2019 (a: gastrocnemii, b: soleus); 11) Guilhem et al., 2013 (a: isokinetic, b: isomass); 12) Kim et al., 2015; 13) Nunes et al., 2025; 14) Pai S et al., 2025; 15) Pincheira et al., 2022; 16) Potier et al., 2009; 17) Quinlan et al., 2021; 18) Reeves et al., 2009; 19) Sharifnezhad et al., 2014; 20) Suskens et al., 2023 (a: nordic grouped muscles, b: diver grouped muscles); 21) Timmins et al., 2016; 22) Walker et al., 2020.

The idea that eccentric training triggers sarcomerogenesis in series (Lynn & Morgan, 1994) is supported by one recent human study, in which microendoscopy suggested a 25 to 49% increase in serial sarcomere number within the biceps femoris long head following Nordic hamstring exercise training (Andrews *et al*., 2025). However, these serial sarcomere number increases are physiologically questionable, as Andrews et al. (2025) also reported an 8% increase in muscle volume so that such increases in serial sarcomere numbers mathematically dictate a reduction in physiological cross-sectional area (PCSA) despite the substantial strength gains reported (Bolsterlee *et al*., 2025). Notably, the estimated serial sarcomere number relied on combining microendoscopy with ultrasound (US) fascicle lengths, and the fascicle length increase was not supported by diffusion tensor imaging-based fiber length changes from the same training study (Pai S *et al*., 2025). Such a discrepancy likely stems from systematic errors inherent to measuring fascicle length within an arbitrary 2D plane across sessions characterized by changes in muscle size (Bolsterlee *et al*., 2015; Mantecón-Tagarro *et al*., 2026). Complementary animal data remain similarly inconclusive: some report negligible in-series sarcomerogenesis following eccentric training (Koh & Herzog, 1998; Morais *et al*., 2020; Chen *et al*., 2020), whereas others report substantial in-series sarcomerogenesis (Butterfield & Herzog, 2006; Hinks *et al*., 2022). Collectively, it therefore remains debated whether eccentric training drives in-series sarcomerogenesis, and whether concentric and eccentric training induce distinct muscle architectural adaptations (Franchi *et al*., 2017; Blazevich *et al*., 2025, 2026; Power *et al*., 2026).

Establishing whether concentric and eccentric training induce distinct muscle architectural adaptations is complicated by several confounding factors. These include the difficulty of isolating the contraction type at the muscle fascicle level during training, matching mechanical loads between training modes, and quantifying pre-to-post measurement error via a control group. Firstly, defining an eccentric contraction (i.e. active fascicle lengthening) based solely on MTU lengthening *in vivo* can be misleading (Faulkner, 2003; Tecchio *et al*., 2024). This is because compliant in-series connective tissues can decouple MTU and muscle fascicle length changes so that muscle fascicles can remain isometric or even shorten while the MTU lengthens (Griffiths, 1991; Roberts *et al*., 1997; Azizi *et al*., 2008). However, fascicle behavior was neglected in previous studies comparing concentric and eccentric training, which classified contraction types based on MTU length changes alone (Blazevich *et al*., 2025). Therefore, the length changes experienced by the muscle fascicles should first be monitored and then strictly controlled to isolate the effect of contraction type on muscle architectural adaptations.

Secondly, imposing equivalent mechanical loading between contraction types remains challenging, because eccentric contractions yield higher force outputs than concentric contractions when performed at the same activation (Katz, 1939). To the best of our knowledge, only four human studies have mechanically matched concentric and eccentric training based on total joint work or average power output (Mayhew *et al*., 1995; Moore *et al*., 2012; Maeo *et al*., 2018; Nunes *et al*., 2025). However, even in these studies, eccentric training involved fewer repetitions than concentric training, and, more importantly, the active muscles were not constrained to generate equivalent forces at similar muscle lengths over matched contraction durations. The same limitation in mechanical load matching applies to animal models; in quadrupeds, uphill vs. downhill running imposes different mechanical loads on the active muscles and respectively dominant hindlimbs vs. forelimbs. Consequently, differences in strength gains and architectural adaptations cannot be attributed to contraction type alone, as the mechanical loading also differed between training conditions.

Finally, an obvious limitation of numerous training studies is the absence of a control group. This omission, coupled with the 20% within-session measurement error previously reported for fascicle length measurements from 2D US (Bolsterlee *et al*., 2015), makes it difficult to distinguish training-induced adaptations from measurement error. To address these three outlined gaps, we conducted a randomized controlled longitudinal study investigating the effects of concentric and eccentric strength training on the torque-angle and estimated force-length relationships of the human tibialis anterior (TA) muscle. We further assessed TA’s muscle volume and 3D muscle architecture with freehand 3D US. We selected the TA because it is rarely trained systematically, possesses an isolated distal tendon, and serves as the primary ankle dorsiflexor (De Zee & Voigt, 2002; Nagayoshi *et al*., 2003). Participants in the training group performed contralateral training, with one leg randomly assigned to concentric training and the opposite leg to eccentric training. This setup enabled our novel torque-angle-time matching strategy to match mechanical loading between concentric and eccentric training, while simultaneously controlling the contraction type at the muscle fascicle level, thereby isolating contraction type as the independent variable.

We hypothesized that mechanically matched concentric and eccentric training would result in: (i) similar strength gains (Mayhew *et al*., 1995), characterized by a uniform vertical shift in both the torque-angle and force-length relationships, and (ii) similar increases in muscle volume (Moore *et al*., 2012). Further, we hypothesized that: (iii) eccentric training would increase fascicle length to a greater extent than concentric training, and (iv) concentric training would increase pennation angle to a greater extent than eccentric training (Franchi *et al*., 2017).

## Methods

### Sample size estimation and participants information

Simulation-based power analysis was performed in RStudio (v4.2.2, Boston, MA, USA) using the Superpower package (Lakens & Caldwell, 2021) to determine the minimum sample size required to achieve at least 80% power to detect changes in our primary variable of interest, muscle fascicle length changes at rest. At the time of study conception, no previous studies had investigated 3D fascicle length changes following concentric and eccentric training and we therefore relied on 2D US data as the most relevant outcome for sample size estimation. Expected effect sizes were derived from published data including at least 9 weeks of strength training, which resulted in a mean Hedges’ *g* of 1.4 (smallest of 95% confidence interval value for concentric *g* = 1.0, eccentric *g* = 1.9). Power simulations indicated that a minimum of 12 participants per group was required to achieve 80% power with a two-tailed alpha level of 5%. For equivalence testing, the smallest effect size of interest (SESOI) was set to *g* = 0.8 and this effect size included both previous literature findings and practical resources and cost considerations (Lakens *et al*., 2018). Equivalence boundaries were evaluated using the TOSTER package and it was calculated that 24 participants would be needed. Consequently, we recruited 26 participants (15 training, 11 control), allowing for up to two dropouts while preserving ∼85% power. Participants were considered dropouts if they were unable to complete the training program (e.g., due to injury) or if they missed more than two training sessions during the 8-week intervention.

The participants gave free written informed consent prior to participating in the study. All participants reported no recent (<24 months) history of lower limb injuries or neuromuscular disorders. The experimental procedures were approved by the local Ethics Committee of the Faculty of Sport Science at Ruhr University Bochum (EKS V 2023_06.1). The study was conducted in accordance with the ethical principles outlined within the declaration of Helsinki with the exception of preregistration. However, hypotheses and statements of expected results were declared *a priori* and are available at the following repository (https://github.com/NeuromecHAHNics/Concentric_vs_Eccentric_TTM_training_study).

### Experimental setup for training and torque-angle relation

The experimental setup was similar to our previous work (Raiteri *et al*., 2023; Tecchio *et al*., 2024). Importantly, a neutral ankle joint angle (i.e., 0°) was defined as a 90^◦^ angle between the tibia (45^◦^ to horizontal) and footplate of the dynamometer adapter (−45° to horizontal), which is termed 0^◦^ plantar flexion (PF) from hereon. The same setup was utilized during the pre- and post-evaluation when the dorsiflexor torque-angle relation was assessed, as well as throughout training. Participants completed a familiarization session one week prior to the pre-evaluation, during which they were introduced to all experimental procedures, including maximal voluntary fixed-end contractions (MVC), and one-repetition maximum (1RM) evaluation (see *1RM evaluation*). Participants also practiced the training mode assigned to each leg (concentric or eccentric) and performed two sets of 8 repetitions at 80% of their limb-specific 1RM to ensure task familiarization. To control for potential systematic order effects, the participant’s starting leg in the familiarization session was randomized, and the starting leg was alternated in all subsequent sessions (training and evaluations).

### 1RM evaluation and torque-angle-time matching

Because of the force-velocity relation, the maximal force a muscle can generate while actively lengthening cannot be reproduced concentrically while the muscle actively shortens (Katz, 1939). We therefore determined the 1RM from the active torque of a maximal concentric contraction, which was then defined as the 100% reference for each leg. The 1RM was determined for each leg separately, giving a distinct 1RM reference torque-angle-time trace for each leg.

Participants were instructed to contract “as fast and hard as possible” throughout the prescribed range of motion (40° PF to -5° PF) and to contract only during the joint rotation. The rotation velocity was set to 15°·s^-1^ with acceleration and deceleration equal to 100 °·s^-2^, resulting in approximately a 3-second rotation. Visual live feedback of the joint (crank arm) angle ensured contractions began at rotation onset. Further, an additional cursor was shown 0.5 s before the end of rotation to cue the participants to start a slow, controlled relaxation phase (see example Figure S2); this was done deliberately so that the rate of torque decline was relatively slow during the concentric contractions, which helped to limit fascicle shortening during the start of the eccentric contractions and thus isolate contraction type (at the fascicle level) as an independent variable (Figure 2). After each contraction, there was a ∼2-s rest before the ankle joint was passively rotated back to the initial position at 40°·s^-1^.

**Figure 2.**
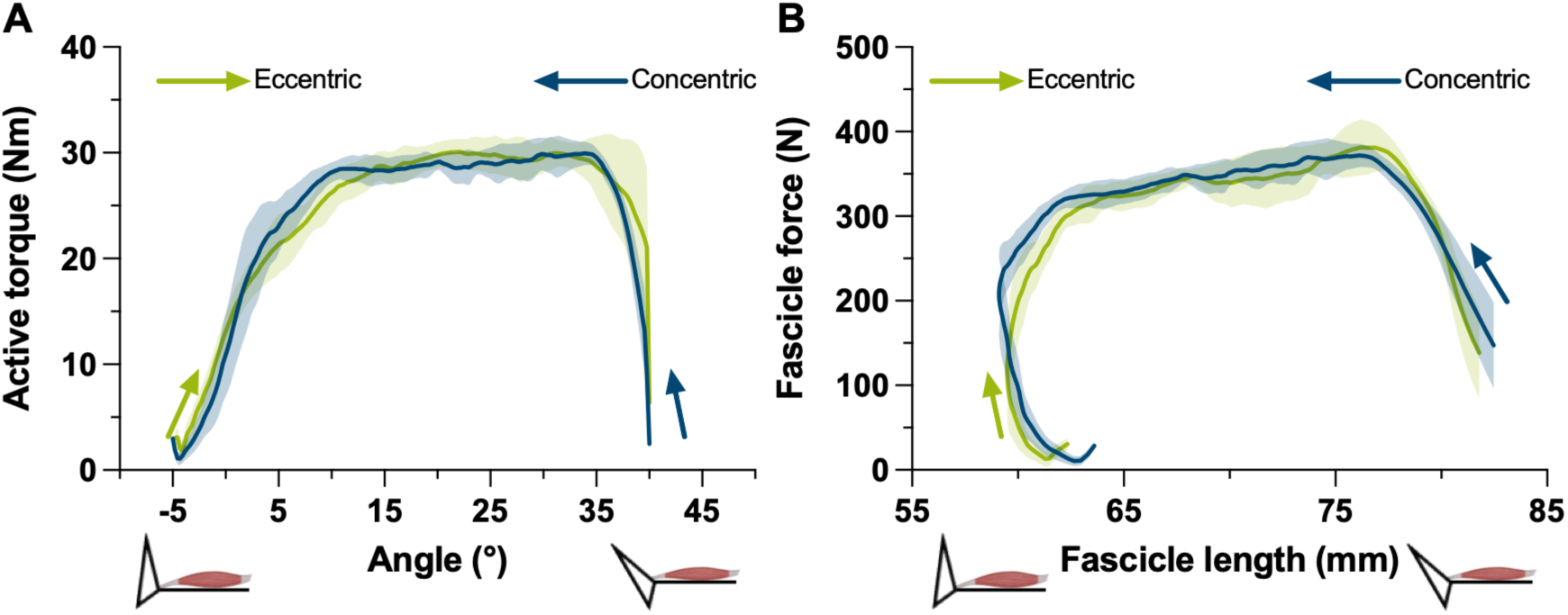
Torque-angle-time matching of concentric and eccentric contractions in the pilot experiment. Active torque over joint angle (A) and estimated active TA fascicle force over fascicle length (B) for one participant. The participant performed two sets of eight concentric and eccentric repetitions at 80% 1RM with the same leg. Blue and green lines show the mean trajectories across repetitions from both sets for concentric and eccentric contractions, respectively, and shaded areas indicate the standard deviation. Arrows indicate the direction of the contraction.

**Figure 3.**
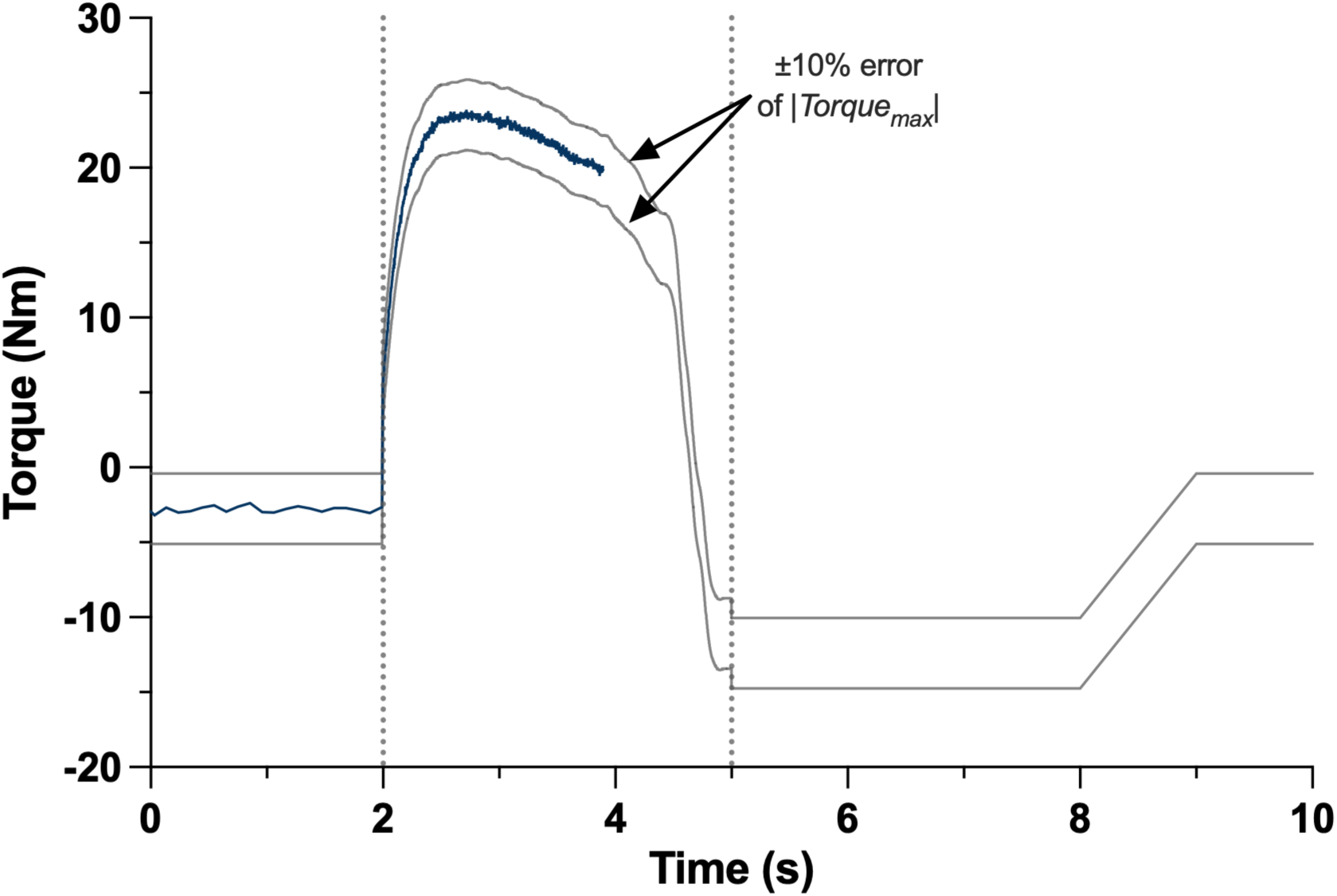
Example torque-time feedback during a repetition at 80% target intensity. The gray lines indicate the tolerance band of ±10% of the peak torque (|Torque_max_|) around the target total (active + passive) torque trace. The blue line shows the participant’s live-feedback torque, which remained within this band, indicating acceptable torque matching. The vertical dotted lines mark the start and end of the active joint rotation.

The 1RM trial was repeated until at least two valid trials were obtained. A trial was considered valid when: 1) active torque onset and offset coincided with the start and end of the joint rotation, respectively, with a maximum allowable deviation of ±150 ms (to account for the duration of the acceleration and deceleration phases); and 2) the torque trace was visually smooth, without abrupt drops or spikes. Among the valid trials, the one with the greatest joint work and peak active torque was selected as the 1RM trial.

The selected 1RM trial was imported into MATLAB (R2021b; MathWorks, Natick, MA, USA), where the active torque was calculated by subtracting the net passive joint torque, measured during the return passive rotation to the initial position. The active torque was then scaled to the prescribed intensities (50% for the warm-up; 75-90% for training, depending on the week, see Table 1). For legs assigned to eccentric training, the scaled active torque trace was reversed in time (e.g. Figure S3), and the joint rotation direction and starting position of the dynamometer footplate were reversed accordingly. Finally, the joint-angle-specific passive torque was added back to obtain the total torque trace. These traces were used to set the target intensity of each session and to verify joint axis alignment in the passive state via the consistency of passive joint torques across training sessions.

**Table 1.**
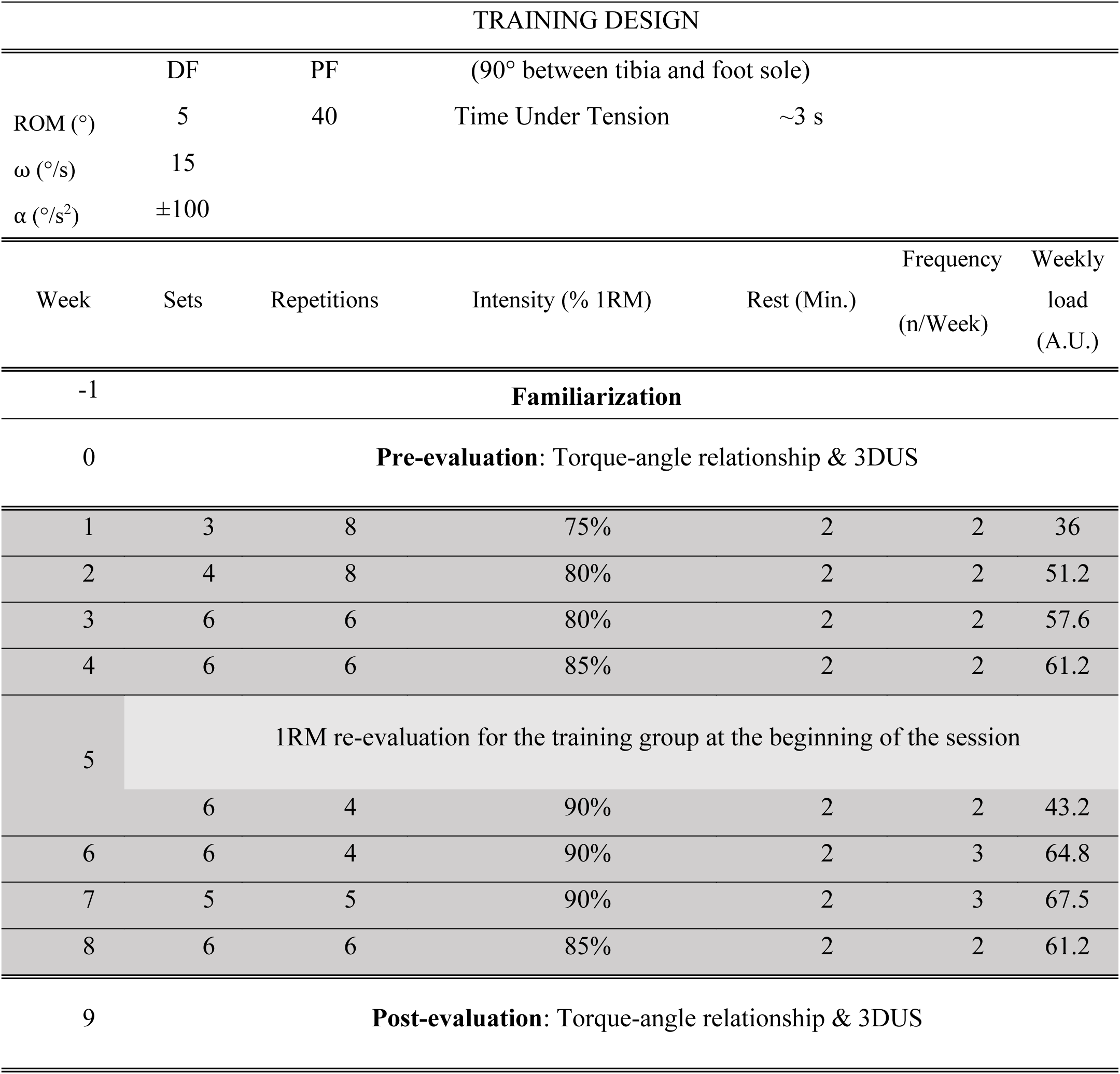
Dorsiflexor training protocol including the joint ankle kinematics and the desired week-by-week training loads (i.e., sets, repetitions, intensity, inter-set rest and frequency). Training load was reduced in week 8 to promote recovery before the post-evaluation.

Prior to the main study, we conducted a preliminary pilot experiment in two participants (*n* = 2) to examine whether the described approach resulted in accurate torque-angle-time matching between concentric and eccentric contractions of the same leg. Each participant performed two sets of eight concentric and eccentric repetitions (random order) at 80% 1RM, which allowed us to check whether the same total (active + passive) torque could be feasibly matched during joint rotation. Further, we used 2D US to track TA muscle fascicle behavior during the contractions, and to estimate internal muscle fascicle work (i.e., the area under the estimated active fascicle force-fascicle length trace). In both participants, matching was effective at both the joint level (external matching) and at the fascicle level (internal matching, Figure 2), with predominant shortening and lengthening for the concentric and eccentric contractions, respectively. Fascicle length changes were similar in magnitude but opposite in direction between contraction types (Figure 2B). Accordingly, our torque-angle-time matching strategy properly allowed contraction type to be isolated as the main independent variable.

### Training protocol

Participants completed an 8-week training program comprising 18 supervised sessions. Training load (repetitions × intensity × frequency) was adjusted weekly and prescribed relative to each participant’s 1RM of the respectively trained leg. The 1RM was assessed at baseline and reassessed at the start of week five to account for early-stage strength gains due to neural adaptations (Folland & Williams, 2007; Pearcey *et al*., 2021). To ensure reproducible torque output within ±10% error, dynamometer settings established at the familiarization and pre-evaluation sessions were saved and reloaded in each session (Isomed2000 “MagicTronic”); footplate and knee-pad positions were recorded on a subject sheet and adjusted as required. After repositioning, each session began with 10 passive rotations and a warm-up set of 10 contractions at 50% 1RM (concentric or eccentric as appropriate) to precondition the MTU (Maganaris *et al*., 2002). Participants then completed the prescribed repetitions and sets at the desired target intensity for that week (see Table 1), with 2 min rest between sets. In the final week, training load was reduced to promote recovery before the post-evaluation. Importantly, the entire training (repetitions and sets at the target intensity) was recorded and analyzed for each participant.

### Torque-angle and force-length relation protocol

The evaluation protocol for the dorsiflexors torque-angle relation and the subsequent estimation of the TA force-length relation was similar to Raiteri et al. (2023). Briefly, each session began with 10 passive ankle joint rotations performed at 15°·s⁻¹ over the prescribed range of motion (ROM), from −5° to 35° PF. The dorsiflexor MTUs were then pre-conditioned with 15 submaximal voluntary fixed-end dorsiflexion contractions at 50-80% of the participant’s subjective maximal effort. Preconditioning involved five contractions at each of three ankle angles (−5°, 15°, and 35° PF), with each contraction including a ∼1-s hold phase followed by ∼1 s of rest.

After a 2-min rest period, MVCs were performed at five ankle angles (−5°, 5°, 15°, 25°, and 35° PF) in a randomized order. These angles were selected based on previous work demonstrating that this range is sufficient to generally characterize the dorsiflexor torque-angle relationship, including both the ascending and descending limbs (Raiteri *et al*., 2023). A minimum of two MVCs were performed at each angle, each lasting approximately 3-5 s. In the first contraction at each angle, participants were given a standardized countdown and instructed to contract “as hard as possible”. Peak active torque (peak-to-peak torque) obtained during this contraction was considered as the initial reference value. In subsequent MVCs at the same angle, visual feedback of the net joint torque was provided within a range corresponding to ±5% of the initial reference value. Participants were asked to perform maximal contractions that exceeded the reference torque. In case the peak active torque of a following contraction was larger than the current reference torque by more than 5%, it became the reference torque for the next contraction. At least 2 min of rest was provided between contractions to minimize fatigue. If the peak torque values of the two contractions differed by ≤5%, testing proceeded to the next (randomized) joint angle. The contraction with the highest peak-to-peak torque at each joint angle was retained for subsequent analysis. Standardized verbal encouragement was provided throughout all maximal contractions.

### Experimental setup for the 3D ultrasound evaluation

During the freehand 3DUS evaluation, participants were lying supine with a pillow beneath the knee of their scanned leg to provide support and to maintain a slightly flexed knee joint position (∼10°, 0° refers to fully extended). The participant’s foot was securely attached to the footplate in the same way as during testing and training. As participants lay on the bench of the dynamometer, the tibia angle relative to the horizontal was approximately 10°, so that a neutral ankle angle of 0° PF was attained with the footplate adjusted to approximately 80° relative to the horizontal (subject specific adjustment), which was verified with an electronic inclinometer (accuracy ±0.1°; Beaspire). Furthermore, a pad was secured over the participant’s thigh to minimize accessory movements and prevent any horizontal sliding of the participant during the trials (see Figure S4). Prior to the experimental trials, joint-angle specific target torques were calculated to ensure that absolute estimated TA muscle forces were matched across different joint angles during fixed-end contractions (see *force-matched conditions for 3D ultrasound evaluation*).

### Force-matched conditions for 3D ultrasound evaluation

During the pre-evaluation, participants performed at least two MVCs at −5° PF. This step was necessary because, with the knee extended, the gastrocnemii were lengthened and passive tension at −5° PF was higher than with the knee flexed during testing and training, which reduced the net dorsiflexion torque participants could produce at more dorsiflexed positions. In a pilot experiment (*n* = 2), peak dorsiflexion torque at −5° PF was ∼7% lower with the knee almost fully extended (∼10°) than with the knee flexed (∼100°). When the difference between the two MVCs with the knee extended was <5%, the higher value was used to calculate the 30% and 60% muscle-force-matched conditions.

To calculate the TA muscle-force matched conditions, the TA moment arm was estimated using a 2^nd^-order polynomial fit based on previous MRI data (Maganaris, 2000). We assumed that the TA moment arm scaled linearly with contraction intensity from rest to MVC. Therefore, the estimated TA moment arm (*r_TA_*) at a target contraction intensity was calculated to account for both joint angle and contraction intensity (see Figure S5).

First, the maximum TA force (*F_TA_*) generated at −5° PF was calculated as:

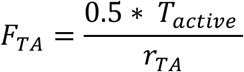

Where *T_active_* is the peak active torque generated during the MVC. Based on Nagayoshi et al. (2003), the TA was assumed to contribute 50% of the total active dorsiflexion torque (further details are disclosed in Tecchio et al., 2024 under *methodological considerations*). Following, the target TA force (*F_tar_*_g*et*_) for the 30% and 60% conditions was determined:

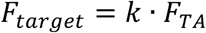

Where *k* represents a 30% or 60% constant. To match the absolute force across all target angles, the required active joint torque (*T_tar_*_g*et*_) at each angle (*θ*, −5°, 15° and 35° PF) was reconstructed as:

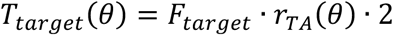

Where *r_TA_*(*θ*) is the angle and intensity-specific TA moment arm. Finally, to provide real-time visual feedback to the participant, the required active torque was added to the passive torque measured at the respective ankle angle. The target forces (0%, 30% and 60%) were matched across ankle angles in the pre- and post-evaluation, enabling the assessment of training-induced architectural adaptations at matched ankle angles and muscle forces.

### Experimental techniques

#### Dynamometry

Net ankle joint torque and joint angle were recorded using a motorized dynamometer (IsoMed2000; D&R Ferstl GmbH, Germany). The system was equipped with a KISTLER torque sensor (Kistler, Sindelfingen, Germany) with an uncertainty of <0.1% (0.4 Nm). Torque and angle signals were acquired and synchronized through a 16-bit analog-to-digital converter (Power1401-3A) using a custom-written script (see Tecchio *et al*., 2024) in Spike2 data acquisition software (version 10.16, 64-bit; Cambridge Electronic Design Ltd., Cambridge, United Kingdom). The data collection system was configured with an input range of ±5 V and was used for recording all input and output signals. All signals were sampled at 2 kHz during the evaluations and at 500 Hz during the training sessions.

#### Ultrasound

TA architecture was imaged using a PC-based ultrasound system (ArtUs EXT-1H; Telemed, Vilnius, Lithuania) equipped with a 128-element linear-array transducer (LV8-5N60-A; B-mode, 8.0 MHz, 64 mm width, 50 mm depth; Telemed). Images were acquired at 33 Hz and the transducer was positioned over the mid-belly of the TA muscle and secured to the skin using a custom 3D-printed plastic frame and adhesive bandage. The transducer placement, as well as the general imaging procedure, were consistent with previous methodology (Tecchio *et al*., 2024).

#### Freehand 3D ultrasound

Freehand 3D ultrasound data were acquired using Stradwin software (v6.02; Treece *et al*., 2003) following a previously validated approach. Further details on the experimental setup and acquisition procedure are provided in Tecchio et al. (2026), which used a similar approach. Briefly, temporal and spatial calibration between the ultrasound system and the motion-capture system was performed in a water bath as previously described (Prager *et al*., 1998). The transducer was tracked using a four-camera motion capture system (Flex 3; OptiTrack, NaturalPoint, Corvallis, OR, USA) with a custom rigid body attached to the transducer. The sampling frequency was set to 67 Hz. All scans were performed by the same trained investigator (PT), who manually swept the transducer transversely over the TA with relatively constant pressure and velocity. During force-matched contractions (i.e., 30% and 60% intensities), scanning started only after the participant reached the target torque and maintained this within ±5% for at least 1.5s. The sweep was then performed during steady-state torque production and lasted approximately ∼21 s, depending on the participant’s shank length. Scans were repeated if the participant’s torque output fell outside the acceptable range for more than 0.5 s or if the 3DUS reconstruction exhibited noticeable jitter. The order of angle and intensity conditions was randomized. To minimize thixotropic effects (Proske *et al*., 1993), a brief contraction (<1 s) was performed before each scan at rest (i.e., 0% intensity).

### Data analysis

#### Torque-angle and force-length relation analysis

All data were processed using custom-written MATLAB scripts. The recordings were synchronized and trimmed according to the first and last digital synchronization pulses of each US recording. Fascicle tracking data were resampled to 2 kHz using linear interpolation to match the sampling frequency of the torque and crank arm angle signals. Torque, crank arm angle, and fascicle data signals were low-pass filtered using a zero-lag dual-pass-corrected (Winter, 2009) second-order 12 Hz low pass Butterworth filter. These processing procedures were consistent with those described previously (Tecchio *et al*., 2024). Active torque was then calculated by subtracting the passive ankle joint torque from the recorded net ankle joint torque derived via a 3^rd^-order polynomial fit to all passive torque values over the prescribed ROM. TA force was then estimated using the steps described under *force-matched conditions for 3D ultrasound evaluation*.

Finally, within the selected contractions at each tested joint angle, the maximum value of the filtered active torque-time trace was identified. The corresponding values of ankle angle, fascicle length, pennation angle and estimated fascicle force were extracted at the same time point. This approach ensured that all variables were evaluated at the instant of maximum active torque across joint angles (e.g., Figure S6).

#### Fascicle tracking

Fascicles from the superficial compartment of the TA were tracked using *UltraTimTrack* (Van Der Zee *et al*., 2025). The fascicle identified and tracked during the passive joint rotations was used as the reference fascicle for tracking during the MVCs at each joint angle within each evaluation session. This approach allowed the same fascicle to be tracked across the conditions rather than selecting a different representative fascicle for each contraction (Raiteri *et al*., 2023).

#### Freehand 3D ultrasound analysis

Before image-volume processing, the TA and its central aponeurosis were manually segmented in Stradview (v7.36). The corresponding meshes were then generated using “Resolution - High” and “Smoothing - Very high” as parameters in Stradview. The resulting rasterized image volume was resliced into an isotropic voxel grid with a voxel size of 0.253 mm. Fully 3D fascicle architecture was subsequently reconstructed using our previously validated approach using all available seeds (Figure 4, Tecchio *et al*., 2026). Further methodological details are provided in the corresponding publication. For each condition, the resulting fascicle length distribution was trimmed to lengths between 30 and 200 mm to exclude implausibly short and long tracts and was used for subsequent statistical analysis. Importantly, the estimated methodological error in fascicle length calculation from the 3D image data is approximately 1.5% (Tecchio *et al*., 2026). Based on a mean human TA fiber length of 77 mm from three cadaveric specimens reported by Wickiewicz et al. (1983), our estimated error corresponds to approximately 1.2 mm. Therefore, differences of this magnitude or less fall within the expected methodological error. In addition, we also computed TA muscle volume enclosed by the triangle-based mesh as:

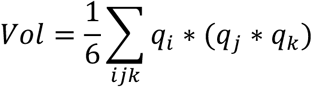

**Figure 4.**
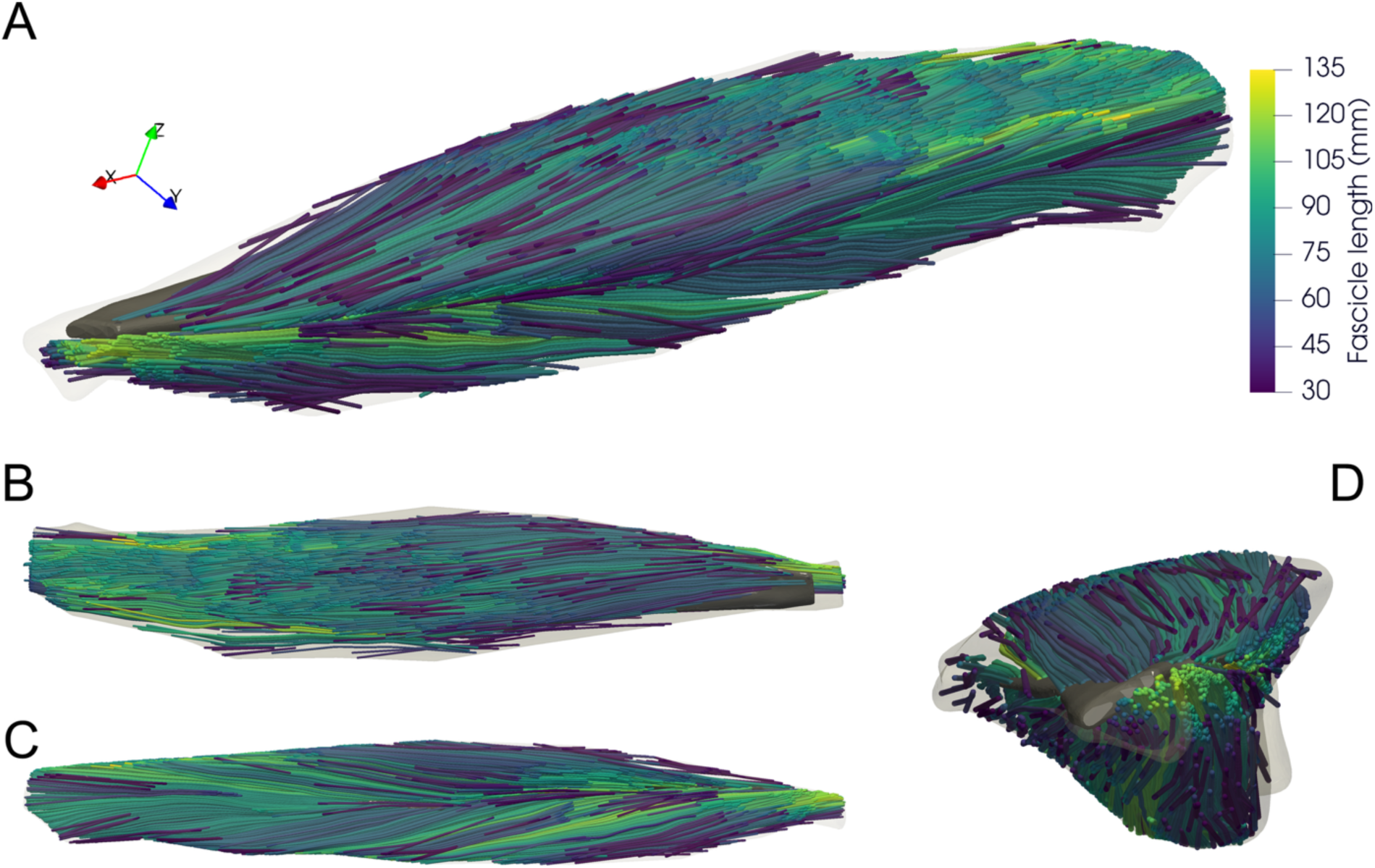
Three-dimensional (3D) reconstruction of TA muscle architecture from different views in one participant. Data is from the 15° PF position at a 60% muscle force-matched condition. A) 3D view of the reconstructed fascicles within the muscle volume, color-coded by fascicle length (30–150 mm, color bar). B) XY view or coronal plane. C) XZ view or sagittal plane. D) YZ view or transverse plane. The three axes in panel A indicate the orientation of the coordinate system, which was defined by the weighted principal component analysis of the central aponeurosis mesh.

Where *q_i_*, *q*_j_, *q_k_* represent the three vertices of each mesh’s triangle *ijk*.

#### Statistics

A two-tailed alpha level was set at 5%, and statistical analyses were performed using R (v4.2.2; R Core Team, 2022). Linear mixed-effects models predicted the outcome variables of peak active torque, fascicle length at rest, pennation angle at rest, and muscle volume using the *lme4* package (Bates *et al*., 2015) with training group (control, concentric, eccentric), time (pre, post) and, where applicable, condition (joint angle) and their interactions as fixed effects. Participant ID was included as a random intercept to account for repeated measures. Standard errors and *p*-values were obtained with *CR2* cluster-robust variance estimation clustered by participant (*clubSandwich*; Pustejovsky & Tipton, 2018) to address potential violations of normality and homoscedasticity from a small sample. Estimated marginal means and contrasts were computed with the *emmeans* package (Lenth & Piaskowski, 2026), with Satterthwaite degrees of freedom (*lmerTest*; Kuznetsova *et al*., 2017). To distinguish training-induced changes from biological variability and measurement error, pre-to-post changes in the training groups were interpreted relative to the changes in the control group. We therefore decomposed the group × time interaction into all three pairwise contrasts of the pre-to-post change (concentric vs control, eccentric vs control, concentric vs eccentric), with a Holm correction for multiple comparisons.

From the 3DUS, both fascicle length and pennation angle data distributions (>6·10^6^ fascicles tracked) were analyzed via the generalized additive mixed model using *bam* (Wood *et al*., 2015). The model accounts for the repeated and nested nature of the fascicle data when analyzing the fascicle length response among ankle angles (−5°, 15°, and 35° PF) and force-matched conditions (0%, 30%, and 60%), before and after training (pre vs. post). Notably, as a result of the algorithm output, the number of successfully tracked fascicles and pennation angles was not fixed among conditions, even in the same participant. Therefore, the structure of the data was taken into account by modeling participant and fascicle numbers as a random intercept, with trial defined by participant, time, ankle angle, and force-matched condition. The primary outcome was the group × time interaction at each combination of joint angle and intensity, expressed as the ratio of the pre-to-post change in each training group relative to control and between training groups (concentric vs control, eccentric vs control, concentric vs eccentric), with a Holm correction for these three comparisons. Results are presented as mean (standard deviation, SD), unless otherwise stated.

## Results

### Training results

Upon study completion, 13 participants (5 women, 8 men) had successfully completed the training plan, while 10 participants (6 women, 4 men) were included in the control group (Table 1).

**Table 2.** Participant characteristics showing age, body mass and height of the control group (n = 10) and the training group (n = 13), shown for all participants and separately for women (W) and men (M). Values are means (SD).

|  | Control |  |  | Training |  |  |
|---|---|---|---|---|---|---|
| *n* (#) | 10 (Total) | 6 W | 4 M | 13 (Total) | 5 W | 8 M |
| Age (years) | 26 (3) | 27 (3) | 25 (1) | 25 (2) | 25 (1) | 26 (1) |
| Mass (kg) | 67 (8) | 63 (3) | 75 (9) | 72 (11) | 63 (5) | 77 (9) |
| Height (m) | 1.74 (0.08) | 1.71 (0.07) | 1.80 (0.09) | 1.76 (0.08) | 1.69 (0.03) | 1.80 (0.08) |

Out of the 13 participants from the training group, only two participants missed two of the 18 training sessions each. Overall, participants completed 98.3% of the prescribed number of repetitions across the training program. The weekly mean joint work increased over the training period (*p* < 0.001, Figure S7) but showed no effect of training mode (*p* = 0.700) or training mode × week interaction (*p* = 0.951). Thus, the weekly joint work and its week-by-week change were similar between concentric and eccentric training (concentric 14.4 (3.0) J, eccentric 14.6 (3.5) J). Furthermore, mean weekly torque-time curves were similar but mirrored between the different training modes (Figure 5).

**Figure 5.**
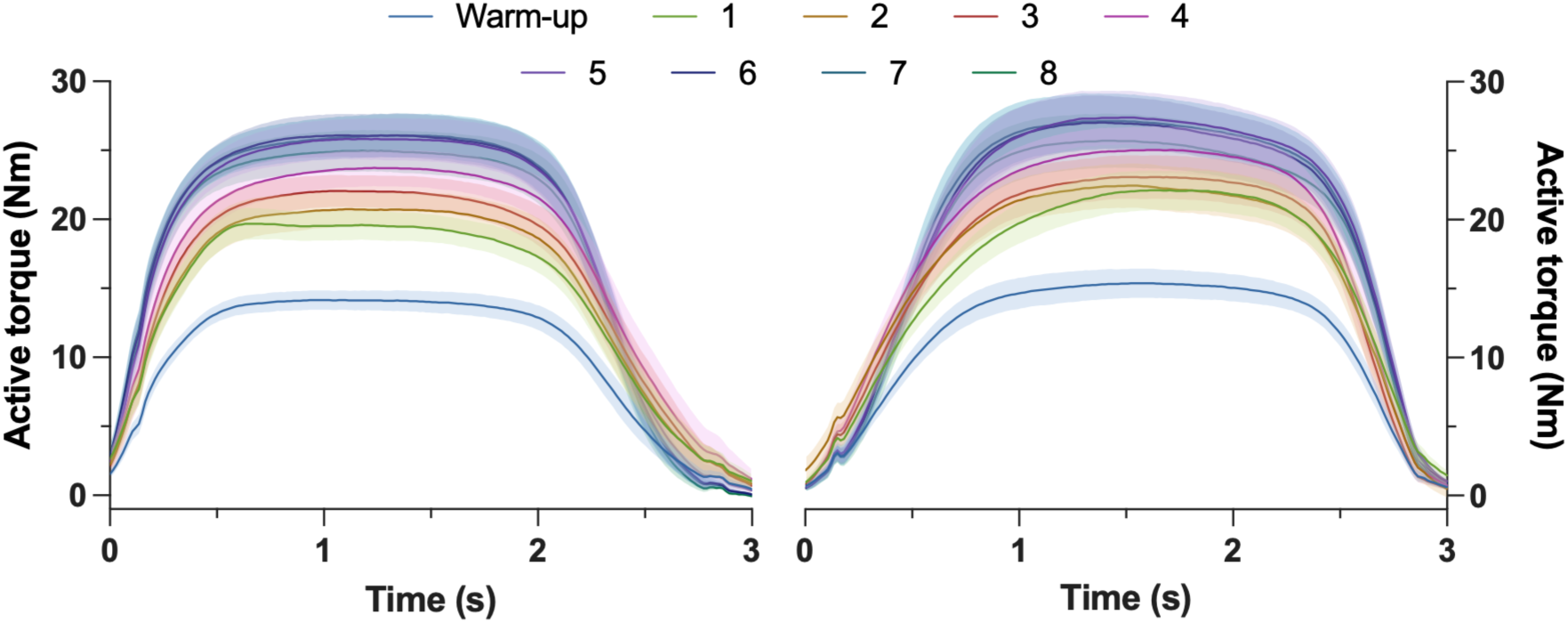
Active torque-time traces over the 8-week training period. The left panel shows the traces of the concentric group, and the right panel shows the traces of the eccentric group (N = 13). Each line represents the mean active torque across participants at the corresponding week. Shaded areas indicate the standard error of the mean, which was chosen over the SD for a clearer visual representation. The warm-up traces indicate the mean weekly active torque produced over time at the start of each training session. Joint kinematics were matched using a dynamometer, so the traces look similar but mirrored as expected.

### Fascicle length at rest from 2D US

Resting fascicle length determined via 2D US increased with progressive plantar flexion (*p* < 0.001), from 57.4 (9.1) mm (mean across all groups) at −5° PF to 74.0 (9.6) mm at 35° PF (Figure 6). At baseline (pre-training), resting fascicle length was not significantly different among groups (*p* ≥ 0.786). Averaged across ankle angles, resting fascicle length remained similar over time (−3.6 (9.8) mm; *p* = 0.284) in the control group. Neither training group showed a significant group × time interaction relative to the control group (*p* = 0.179 for concentric training and *p* = 0.054 for eccentric training). Resting fascicle length non-significantly increased by 4.0 (13.1) mm following concentric training and by 8.6 (16.4) mm following eccentric training. These 4–9 mm mean changes in resting fascicle length between training groups were accompanied by substantial between-subject variability (random-intercept SD = 8.9 mm and residual within-subject SD = 8.2 mm).

**Figure 6.**
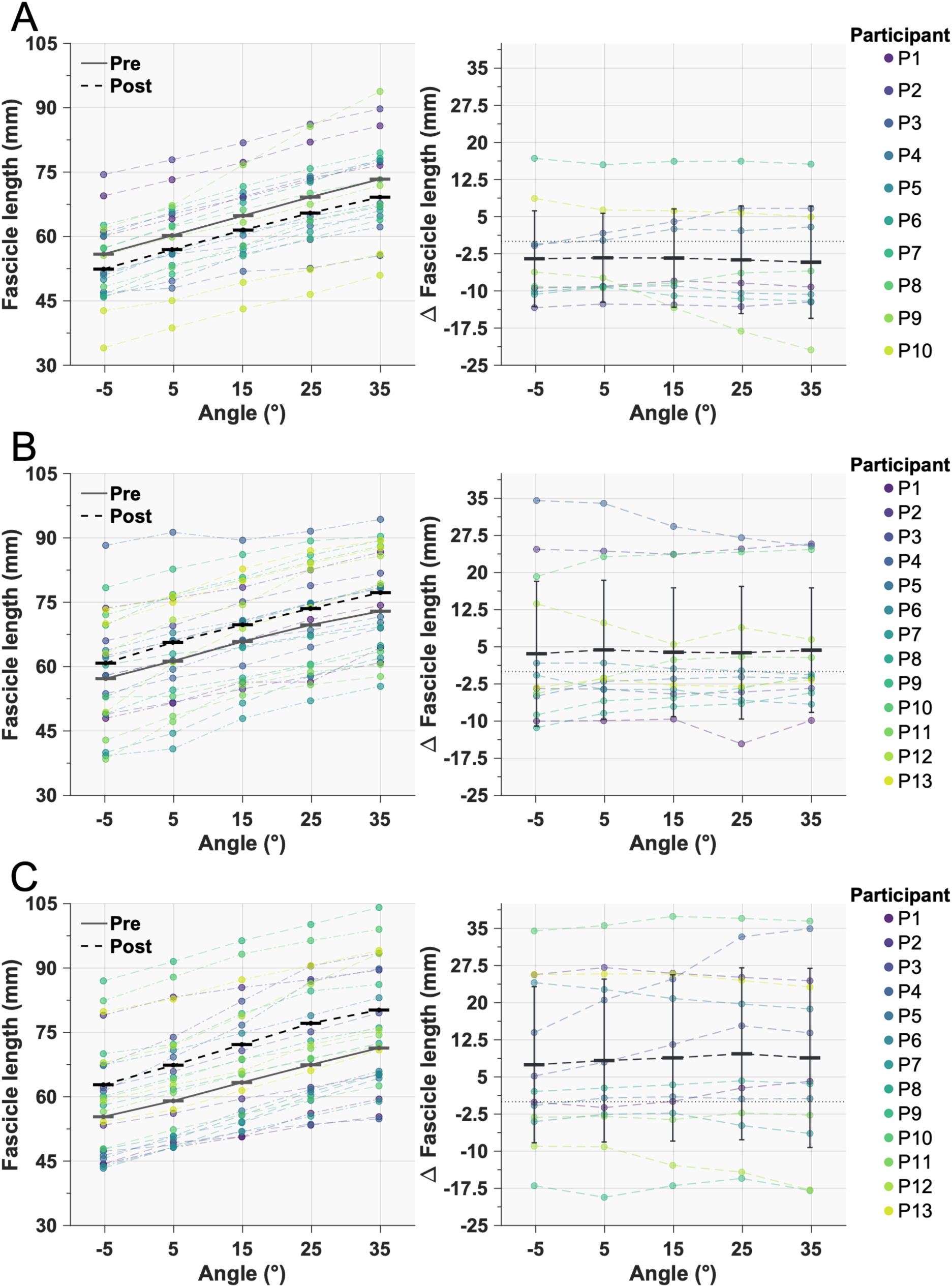
TA resting fascicle length of the superficial compartment before and after training across joint angles. Pre to post-training differences in resting fascicle length at five ankle angles (−5° to 35° PF, step of 10°) between (A) control, (B) concentric and (C) eccentric training groups. Left panels: individual participant resting fascicle length - angle traces (colored dashed lines) along with pre-training (gray solid curve) and post-training (black dashed curve) group means. Right panels: individual participant changes over the 8-week period (ΔFascicle length, colored dashed curves) together with group mean changes (black solid bar) with error bars indicating standard deviations. The horizontal dotted lines represent zero. Participants are color coded in both panels (right column legends, P1-P13).

### Pennation angle at rest from 2D US

Resting pennation angle determined via 2D US decreased with progressive plantar flexion (*p* ≤ 0.002), from 11.9 (2.5)° (mean across all groups) at −5° PF to 9.2 (2.3)° at 35° PF (Figure 7). At baseline (pre-training), resting pennation angle was not significantly different among groups (*p* ≥ 0.229). Averaged across ankle angles, resting pennation angle increased by 3.0 (3.9)° in the control group over time, whereas it was similar following both concentric training (0.0 (3.0)°) and eccentric training (−0.9 (3.7)°). Relative to the control group, pre-to-post changes differed at 5° PF in the concentric group (Holm-adjusted *p* = 0.047), and at −5° and 5° PF in the eccentric group (Holm-adjusted *p* ≤ 0.018), but not at more plantarflexed angles (Holm-adjusted *p* ≥ 0.069). Concentric and eccentric training did not differ from each other at any angle (Holm-adjusted *p* ≥ 0.328). These group × time differences therefore reflect an increase in the control group rather than a change following training. Between-subject (random-intercept SD = 2.2°) and residual within-subject variability (SD = 2.2°) were similar.

**Figure 7.**
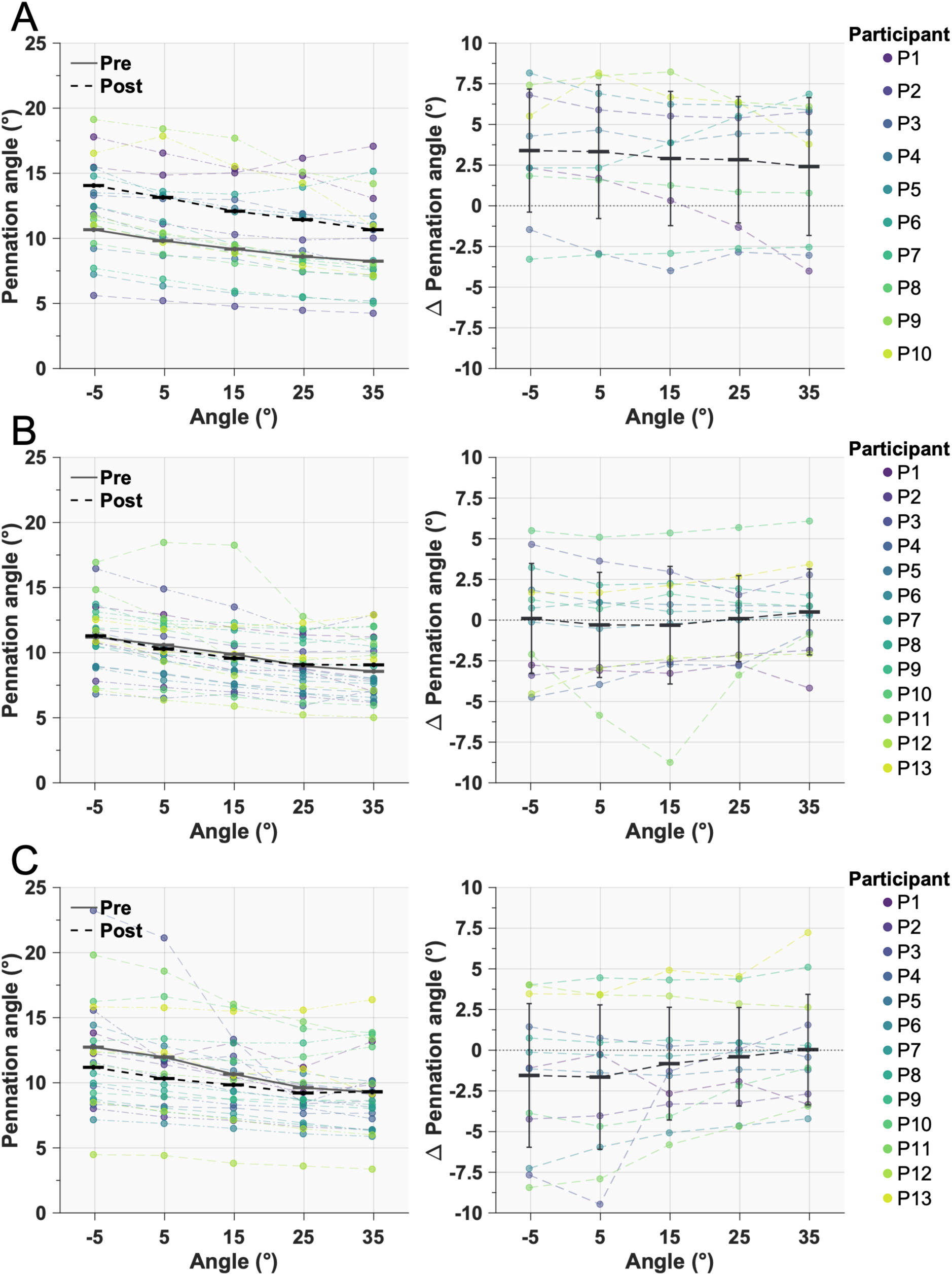
TA resting pennation angle of the superficial compartment before and after training across joint angles. Pre to post-training differences in resting pennation angle at five ankle angles (−5° to 35° PF, step of 10°) between (A) control, (B) concentric and (C) eccentric training groups. Left panels: individual participant resting pennation angle - angle traces (colored dashed lines) along with pre-training (gray solid curve) and post-training (black dashed curve) group means. Right panels: individual participant changes over the 8-week period (ΔPennation angle, colored dashed curves) together with group mean changes (black solid bar) with error bars indicating standard deviations. The horizontal dotted lines represent zero. Participants are color coded in both panels (right column legends, P1-P13).

### Torque-angle relationship

Peak active torque varied across ankle angles, with the highest values observed at 5° and 15° PF and the lowest at 35° PF (Figure 8). At baseline (pre-training), active torque did not significantly differ between the control and training groups across joint angles (*p* ≥ 0.731) and active torque remained similar in the control group post training (*p* = 0.393). Relative to the control group, pre-to-post changes were significantly greater following both concentric training (*p =* 0.035) and eccentric training (*p =* 0.018). Active torque significantly increased at −5° PF following concentric (2.8 (5.8) Nm, *p* = 0.048) and eccentric training (3.3 (6.2) Nm, *p* = 0.030). Active torque also significantly increased at 5° PF following eccentric training (3.5 (5.9) Nm, *p* = 0.013). The increase in active torque at 5° PF following concentric training was similar to the eccentric group (2.6 (6.5) Nm, *p* = 0.115), but not significant because of one outlier (Fig. 8B, without outlier P11: 3.2 (5.8) Nm, *p* = 0.015). The pre-to-post differences between concentric and eccentric training groups were not significant at any joint angle (Holm-adjusted *p* ≥ 0.244). Overall, these findings indicate that concentric and eccentric training resulted in similar increases in active torque relative to the control group at the two most dorsiflexed ankle angles, whereas no significant strength gains were apparent following either training mode at the more plantarflexed ankle angles.

**Figure 8.**
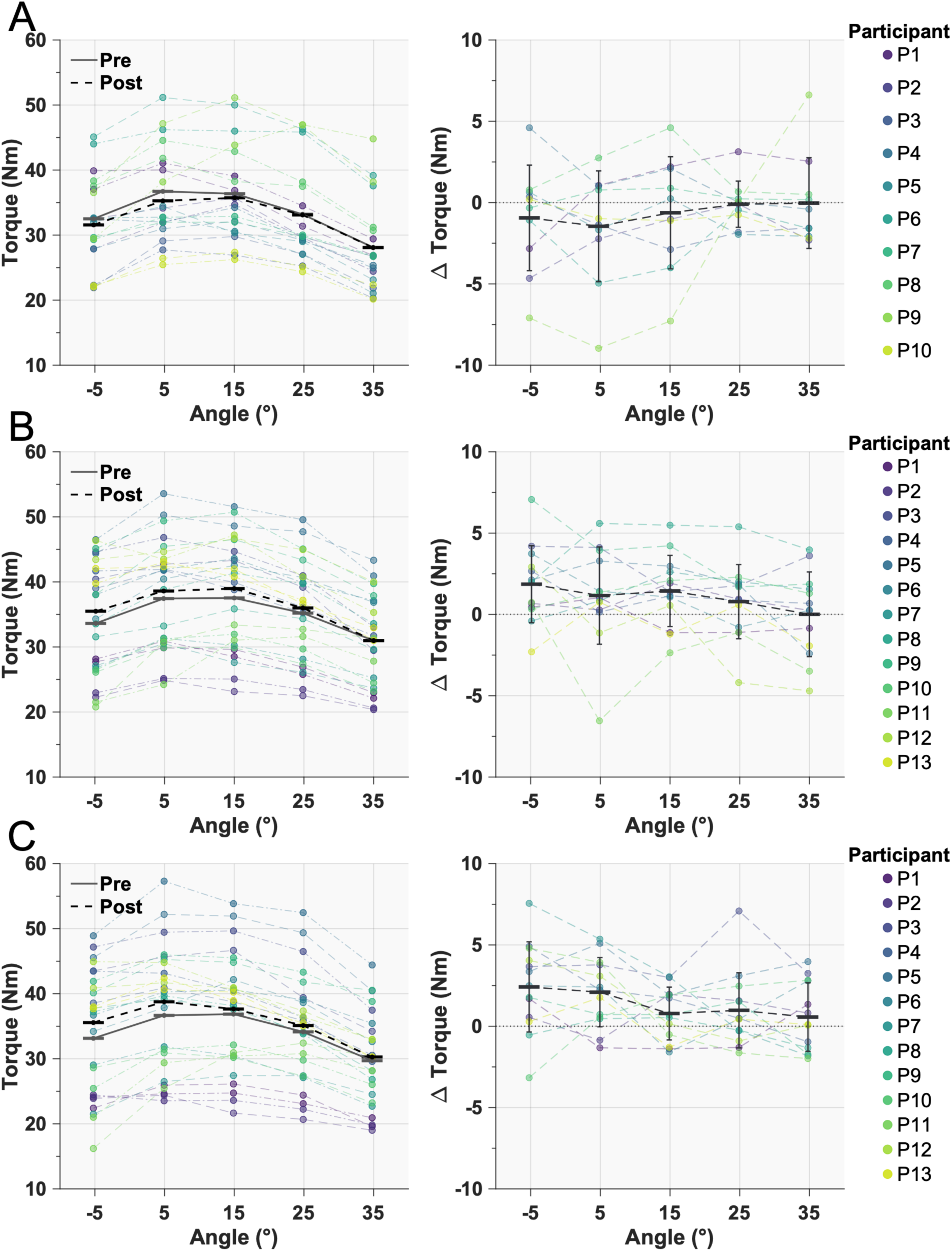
Peak active dorsiflexion torque before and after training across joint angles. Pre to post-training differences in peak active torque at five ankle angles (−5° to 35° PF, step of 10°) between (A) control, (B) concentric and (C) eccentric training groups. Left panels: individual pre-post torque-angle curves (colored dashed lines) along with pre-training (gray solid curve) and post-training (black dashed curve) group means. Right panels: individual participant changes over the 8-week period (ΔTorque, colored dashed curves) together with group mean changes (black solid bar) with error bars indicating standard deviations. The horizontal dotted lines represent zero. Participants are color coded in both panels (right column legends, P1-P13).

### Force-length relationship (at the fascicle level from 2D US)

Due to the large within-subject variability over time in resting fascicle length (SD ≥ 10 mm), as well as the added variability introduced by estimating active muscle force from active joint torque, we only performed descriptive statistics on the force-length relationship. Peak estimated fascicle force varied across ankle angles, with the highest values observed at 15° PF (Figure 9). Estimated fascicle force progressively increased from −5° to 15° PF before progressively decreasing from 25° PF (Figure 9). At baseline (pre-training), active fascicle length determined via 2D US progressively increased with increasing PF, ranging from 38.8-40.7 mm at −5° PF to 60.7-62.6 mm at 35° PF. Following training, active fascicle length was shorter in the control group across all ankle angles (−3.3 to −4.9 mm, Figure 9A), whereas longer fascicles were observed across all ankle angles following both concentric and eccentric training. The concentric group showed increases of approximately ∼3.4-5.5 mm across ankle angles (Figure 9B), while increases in the eccentric group ranged from 5.6-9.1 mm (Figure 9C). Pre-to-post changes in active fascicle force were small in the control group (-7 to +5 N) and generally larger in the training groups, ranging from +1 to +18 N in the concentric group and +7 to +20 N in the eccentric group. Overall, the pre-and-post force-length relationships showed a similar pattern between concentric and eccentric groups, with active fascicle length increasing with plantarflexion and active fascicle force peaking at 15° PF.

**Figure 9.**
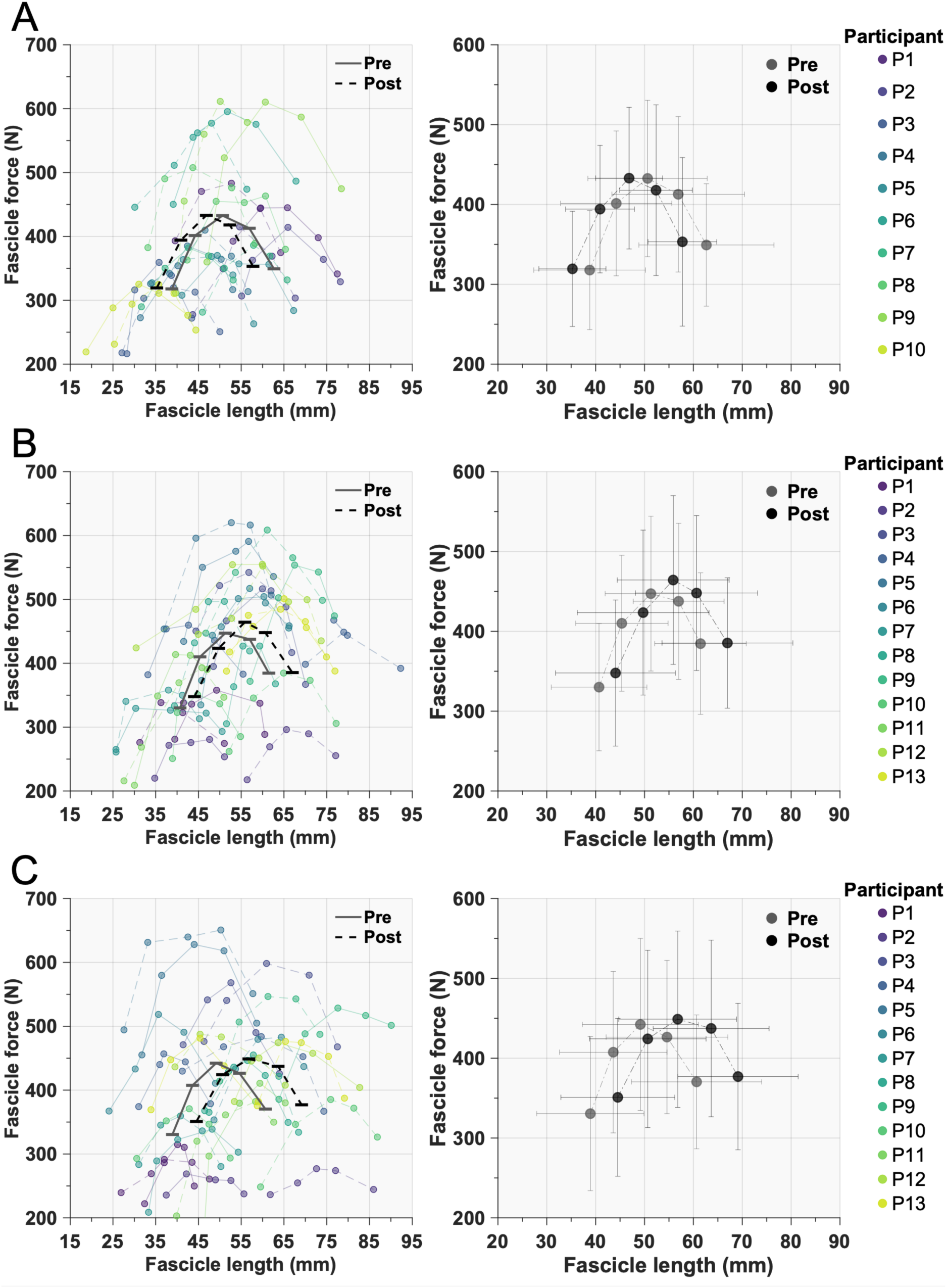
Estimated TA active fascicle force-length relationship before and after training. Pre-to-post 8-week period differences in active fascicle force over active fascicle length at five ankle angles (−5° to 35° PF, step of 10°) among (A) control, (B) concentric and (C) eccentric training groups. Left panels: individual participant pre-to-post force-length curves (colored dashed lines) along with pre-training (gray solid curve) and post-training (black dashed curve) group means. Right panels: group mean operating curves before (gray circles) and after (black circles) training with error bars indicating standard deviations along fascicle length (x-axis) and estimated fascicle force (y-axis). Participants are color coded (right column legends, P1-P13).

### 3D ultrasound scans

The mean scanning duration during 3DUS acquisitions was 20.9 (2.7) s, 20.8 (3.2) s and 21.5 (3.0) s and the mean scanning velocity was 12.1 (2.0) mm·s⁻¹, 13.3 (2.9) mm·s⁻¹ and 12.9 (2.7) mm·s⁻¹, for the control, concentric and eccentric groups, respectively. For the same respective groups, the sampling density averaged 57 (9) frames·cm⁻¹, 53 (11) frames·cm⁻¹, and 54 (10) frames·cm⁻¹. Therefore, all groups exceeded the ∼33 frames·cm⁻¹ threshold recommended for achieving >80% detail in 3D voxel reconstructions (Nikolaev *et al*., 2022). The average sampling frequency was 66.7 (0.7) fps for all three groups (Figure S8).

### Muscle volume

As muscle volume remains nearly constant during contraction (Baskin & Paolini, 1967), we averaged the TA muscle volume among ankle angles and contraction intensities in pre- versus post evaluations to quantify the time × group interaction. To assess 3DUS segmentation repeatability, the intra-session coefficient of variation (CV) of TA volume across the nine (3 ankle angles × 3 contraction intensities) conditions was calculated for each participant and time point and then averaged within each group and at each time point. Mean CV was ≤ 2.8% among groups and time points (Table S1).

At baseline (pre-training), TA muscle volume was not significantly different among groups, with means ranging from 110.7 mL in the control group to 115.6 mL in the eccentric group (mean differences = −4.9 mL to 2.6 mL, Holm-adjusted *p* ≥ 0.675; Figure 10). TA muscle volume did not significantly change over time in the control group (+0.3 mL, *p* = 0.574, Figure 10A). The concentric training group showed a significant group × time interaction relative to the control group (*p* = 0.026), whereas the eccentric training group did not (*p* = 0.666). However, pre-to-post differences following training were not significantly different relative to the control group (concentric: 2.6 mL, Holm-adjusted *p* = 0.060; eccentric: −0.5 mL, Holm-adjusted *p* = 0.663; Figure 10B-C).

**Figure 10.**
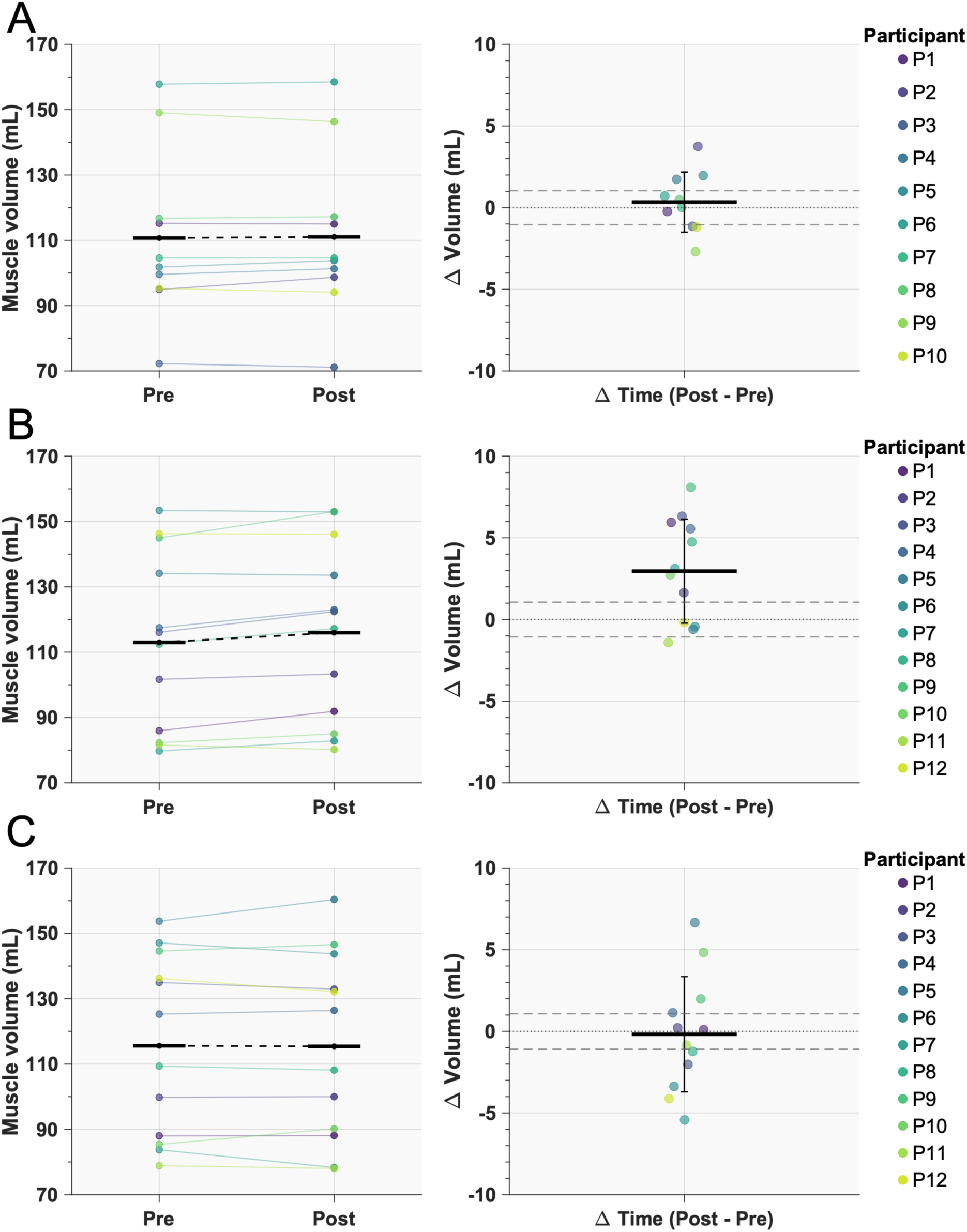
TA muscle volume before and after the 8-week training period. Pre-to-post differences in TA muscle volume in the (A) control, (B) concentric and (C) eccentric training groups. Left panels: individual subject pre-to-post paired values (colored dots) along with pre-training and post-training group means (black horizontal bars). Right panels: individual participant changes over the 8-week training period (ΔVolume, colored dots) together with group mean changes (black solid bar) with error bars indicating standard deviations. The horizontal dotted line at 0 mL indicates no change, and dashed lines indicate the expected measurement error, calculated as the between-session coefficient of variation of the control group (0.938%) multiplied by the mean pre-training volume of each group. Participants are color coded for both panels (right column legends, P1-P12). One participant from the training group is missing due to injury before the post 3D US evaluation.

### Fascicle length from 3D US during force-matched conditions

Pooled across groups and time points, fascicle length increased with increasing PF (−5°: 84.1 (8.8) mm; 15°: 89.2 (8.8) mm; 35°: 94.7 (8.2) mm; Figure 11A) and decreased with increasing contraction intensity (0%: 92.0 (9.1) mm; 30%: 89.2 (8.2) mm; 60%: 86.6 (8.6) mm, Figure 11B), as expected. For the control group at baseline, resting and active fascicle lengths were significantly affected by ankle angle (*p* < 0.001) and contraction intensity (*p* < 0.001), and there was a significant ankle angle × intensity interaction (*p* < 0.004). Pre-to-post changes in fascicle length from 3D US were not significant in the control group (*p* = 0.381) and ranged from −2.0 to −0.1 mm (SD = 4.9 mm). For the concentric group, pre-to-post changes ranged from −1.3 to −0.5 mm (SD = 5.6 mm), whereas for the eccentric group, changes ranged from −3.8 to -0.6 mm (SD = 6.9 mm), with the largest decreases observed at −5° (−3.8 mm) and 15° PF (−2.6 mm) at rest. However, pre-to-post changes in the concentric and eccentric groups did not significantly differ from those observed in the control group among any condition (Holm-adjusted *p* ≥ 0.271 for all comparisons). Substantial between-subject variability (pooled SD = 8.2-9.1 mm across angles and intensities) likely contributed to the absence of statistically significant group-by-time interactions. Overall, fascicle lengths from 3D US were thus similar among groups across the 8-week training period (Figure 11C-D).

**Figure 11.**
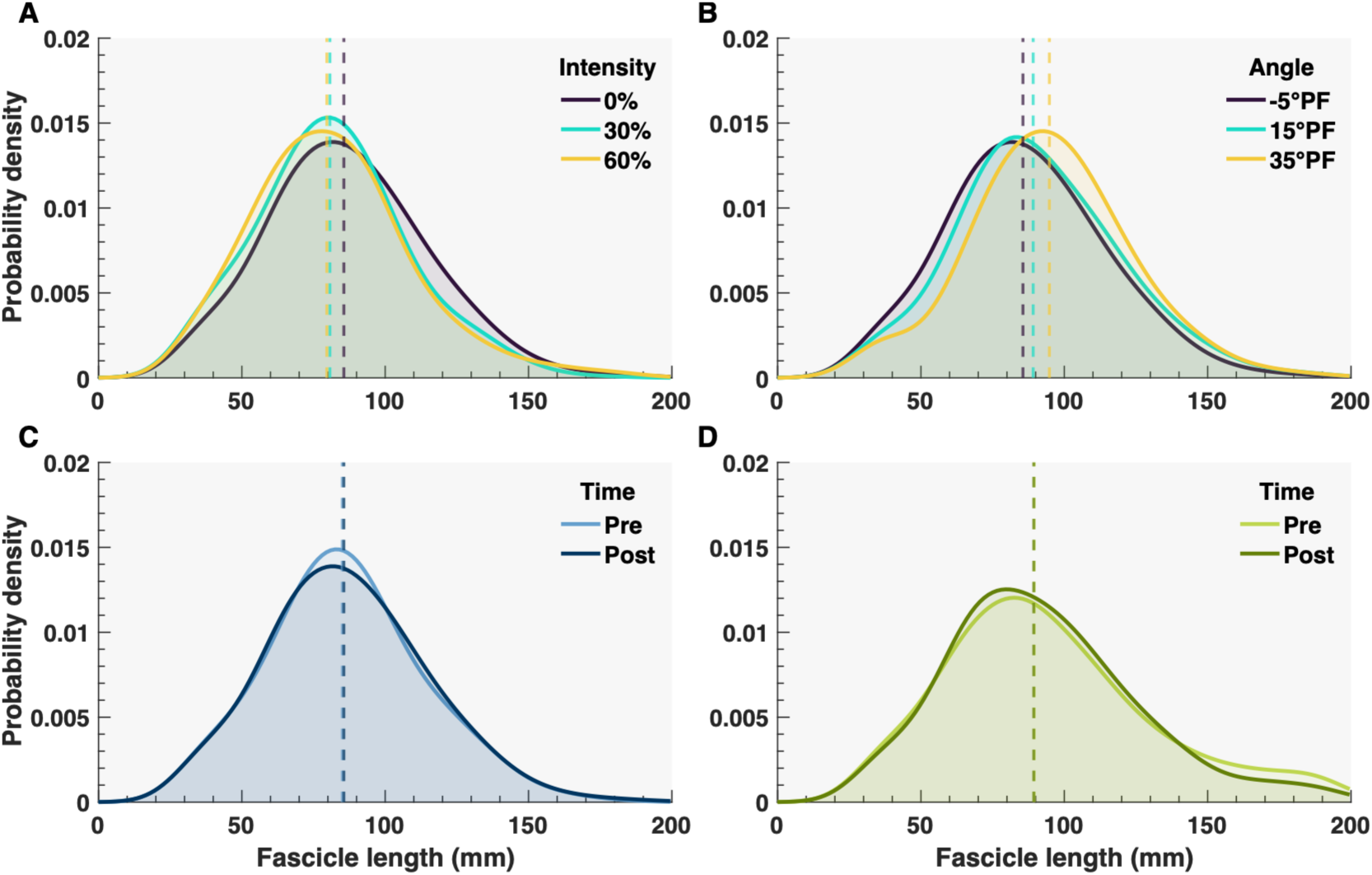
Example of TA fascicle length distributions determined from 3D US among contraction intensities, ankle angles and time points. Curves are kernel density estimates of fascicle length computed for each participant and then averaged across participants (bandwidth = 10 mm). Vertical dashed lines indicate the median fascicle length of each distribution. A) Effect of contraction intensity (0, 30 and 60%) at −5° PF in the concentric group, post-training. B) Effect of ankle angle (−5°, 15° and 35° PF) at rest (0% intensity) in the concentric group, post-training. Effect of the 8-week training period (pre vs. post) at −5° PF at rest in the concentric (C) and eccentric groups (D). By comparing C and D to A and B, it is apparent that the median shifts in fascicle length following training were smaller than those due to contraction and passive muscle-tendon unit lengthening.

### Pennation angle from 3D US during force-matched conditions

Pooled across groups and time points, pennation angle decreased with increasing PF (−5°: 5.2 (0.5) °; 15°: 5.0 (0.5) °; 35°: 4.8 (0.4) °, *p* < 0.05) and increased with increasing contraction intensity (0%: 4.8 (0.4) °; 30%: 5.0 (0.5) °; 60%: 5.2 (0.5) °, *p* < 0.001), as expected. Furthermore, a significant angle × intensity interaction (*p* < 0.006) was observed, mirroring the fascicle length change results. However, this interaction did not differ among training groups or time points (all Holm-adjusted *p* ≥ 0.51). At baseline (pre-training), the effect of contraction intensity differed slightly between the concentric and control groups (*p* = 0.037), whereas no other training-by-time differences in the contraction intensity effect reached significance (all *p* ≥ 0.174). Pre-to-post changes in pennation angle in the control group ranged from +0.01 ° to +0.19 ° (remaining below 0.2 ° across all tested conditions). In the concentric group, pre-to-post changes ranged from +0.11 to +0.30 °, whereas in the eccentric group, changes ranged from −0.01° to +0.27 °. The largest increase was observed in the concentric group at −5° PF and 60% contraction intensity (+0.30 °; eccentric at the same condition: +0.27 °). However, pre-to-post changes in the eccentric and concentric groups did not significantly differ from those observed in the control group in any condition (Holm-adjusted *p* = 1.000 for all comparisons). Overall, pennation angles from 3D US were thus similar among groups across the 8-week training period.

## Discussion

In the present study, we mechanically matched the load between concentric and eccentric training and isolated contraction type at the fascicle level to evaluate the effect of contraction type on the ankle dorsiflexor strength gains and architectural adaptations within the TA muscle following 8 weeks of training. We found that active dorsiflexion torque increased similarly in both the concentric and eccentric groups following training relative to a control group at −5° and 5° PF, but there were no clear differences between the two training modes on the architectural adaptations within the human TA. Importantly, the directions of architectural adaptation differed when based on 2D US versus 3D US, with 3D US showing a lower between-session CV (3.7% vs. 10.3% across −5°,15°, and 35° PF at rest) in the control group, that was similar to the pre-to-post mean differences in the training groups. Consequently, when matching for mechanical load and applying an imaging method that is not inherently limited in determining absolute fascicle lengths, we found that concentric and eccentric training did not induce distinct muscle architectural adaptations.

Our first hypothesis, that strength gains would be similar between training modes and characterized by a vertical shift in the torque-angle relationship, was partly supported. Both concentric and eccentric training similarly increased active dorsiflexion torque relative to the control group, which is in line with previous studies matching total joint work or power (Mayhew *et al*., 1995; Moore *et al*., 2012). However, the strength gains we observed were only apparent in the two most dorsiflexed positions we tested (∼8% at −5° PF and ∼4% at 5° PF) and were absent in the more plantarflexed positions (∼0-4% between 15° and 35° PF). These angle-specific adaptations are consistent with previous dorsiflexor training studies (Chen & Power, 2019; Fig. 3A, eccentric group; Nunes *et al*., 2025; Fig. 3, concentric group). Such specificity may partly reflect length-dependent changes in neural drive, as higher firing rates of higher-threshold TA motor units have recently been reported in shortened compared with lengthened positions during submaximal contractions (Hirono *et al*., 2026). Moreover, given that training can induce adaptations in TA motor unit behavior (e.g., increased doublets or discharge rate, Van Cutsem *et al*., 1998; Del Vecchio *et al*., 2019), these adaptations may also vary across joint angles, but this goes beyond the scope of what this study sought to assess and should be more thoroughly investigated with the use of high-density surface EMG in the future (e.g., Cudicio *et al*., 2022).

Our second hypothesis, that TA muscle volume would increase similarly following concentric and eccentric training, was not supported, as no significant increases were observed after 8 weeks. This is in contrast with previous findings of similar muscle size increases following concentric and eccentric training when matched for total joint work (Moore et al., 2012). However, the concentric group in our results showed a numerically more consistent increase (∼3–4%, adjusted *p* = 0.062) than both control (CV = 0.94%) and eccentric groups, contrary to the findings from Maeo et al. (2018). We speculate that this potential morphological adaptation may be due to the greater neural drive required during concentric versus eccentric contractions to produce a given force (Bigland & Lippold, 1954), likely leading to a greater active muscle volume and increased local metabolic stress. Metabolic stress may also influence motor unit recruitment as fatigue develops, although its direct contribution to hypertrophy remains unclear (Van Every *et al*., 2026). Whether higher-intensity training or a longer training duration would lead to distinct volume adaptations between training modes remains to be tested.

Our third hypothesis, that eccentric training would increase resting fascicle lengths more than concentric training, was also not supported, though the interpretation depends on how fascicle length was estimated. From 2D US data, fascicle length at rest increased numerically in both training groups (concentric: +4.0 mm; eccentric: +8.6 mm) and decreased in the control group (−3.6 mm), yet the linear mixed-effects model showed no significant group differences (Holm-adjusted *p* ≥ 0.105), which were masked by high variability (∼13 mm in the concentric and ∼16 mm in the eccentric group). These observations support the idea that 2D US is inherently limited in estimating absolute fascicle lengths and that the measurement error compounds from image misalignment between sessions (Bolsterlee *et al*., 2015). This compounding pre-to-post measurement error might help to explain much of the spread in fascicle length adaptations found in the literature (Figure 1). Therefore, using 2D US to monitor training-induced architectural adaptations might be inherently limited (e.g. Balshaw *et al*., 2026) and even systematically biased following training as we observed opposite directions in the fascicle length adaptations between the control and training groups that were not apparent from 3D-US-based measurements.

3D US yielded more consistent fascicle length estimates between sessions in the control group, with pre-to-post changes of ∼1-2 mm in all conditions and reduced within-subject variability (4.9 mm). Our fascicle length data from 3D US therefore does not support the hypothesis that eccentric training preferentially increases fascicle length, potentially through sarcomerogenesis in series. However, 3D US cannot capture adaptations at the microscopic level, such as changes in sarcomere number (Lynn & Morgan, 1994) or sarcomere lengths within muscle fibres (Pincheira *et al*., 2022). Furthermore, the arrangement of fascicles within whole muscle is more complex than typically assumed (see Figure 4, and e.g. Infantolino *et al*., 2012), and potential changes in this complexity cannot be ruled out.

Similar to fascicle length, pennation angle did not adapt following training and our fourth hypothesis, that concentric training would increase pennation angle more than eccentric training, was not supported. From resting 2D US measurements, pennation angle increased in the control group (+3.0°), whereas it remained largely unchanged following both concentric (+0.0°) and eccentric training (−0.9°). The observed group differences therefore reflected an increase in the control group rather than training-induced changes. This interpretation was further supported by the 3D US measurements, where pre-to-post changes remained below 0.3° across all conditions and did not differ among groups. Accordingly, our findings provide no evidence of concentric training-induced increases in pennation angle, and thus no indirect evidence of sarcomerogenesis in parallel.

Although the absolute pennation angles measured using 3D US were relatively low (∼5°), they responded as expected to changes in ankle angle and contraction intensity, suggesting sensitivity to physiologically relevant changes. Yet, such low values may partly reflect how we defined pennation angle, as pennation angles in the TA have been shown to decrease from ∼15° near the muscle belly to 6° near the ankle (Hiblar *et al*., 2003). We considered only fascicle vectors within 3 mm of the aponeurosis mesh, thus constraining our analysis to fascicles that lie close to the aponeurosis origin, where fascicles run nearly parallel to it, which potentially underestimates our measured pennation angles. Moreover, pennation angle depends on the plane of section (Gans, 1982), which in our study was defined by the longitudinal axis of the central aponeurosis. Estimating pennation relative to the local normal of the aponeurosis may provide a more anatomically representative measure, although this approach remains sensitive to mesh definition (Bolsterlee *et al*., 2015; Chiu *et al*., 2020) and the functional significance of pennation angle itself remains unclear (Lieber, 2022).

The uncertainty in estimating the muscle’s line of action to define pennation angle, together with the broad distribution of fascicle lengths within the TA volume, also challenge the definition of PCSA. PCSA is commonly used to interpret changes in strength and muscle architecture (Lieber & Fridén, 2000), and it is usually derived at rest from a single, representative fascicle length at the optimal length or angle for isometric force production (Folland & Williams, 2007). However, our 3D US data show that the TA contains a broad distribution of fascicle lengths (Figure 10), which changes with joint angle and contraction intensity. For a given muscle volume, such a distribution implies numerous PCSA values within the same muscle, as fascicles in different muscle regions operate at different lengths relative to their optima. A single PCSA value derived from one fascicle at rest may therefore oversimplify whole muscle adaptations to strength training (Folland & Williams, 2007).

## Limitations

A few limitations should be considered. Firstly, training was performed at 75–90% of concentric 1RM, which represents a submaximal load relative to the greater force capacity during eccentric contractions. Although this allowed us to match mechanical loading between modes, our design cannot establish whether exploiting the greater force capacity during eccentric contractions would produce different adaptations. Indeed, meta-analytic evidence suggests that the greater strength and muscle mass gains often reported following eccentric training may be related to the higher loads typically used (Roig *et al*., 2009). However, contraction mode and mechanical load were confounded in previous studies.

Secondly, we assessed strength during fixed-end contractions only, and therefore we cannot exclude contraction-specific strength adaptations (Maeo *et al*., 2018; Spudić *et al*., 2026). Similarly, the transferability of the observed strength gains at short MTU lengths to more complex movements and everyday activities was not assessed. Thirdly, we cannot rule out a potential contralateral training effect. However, the size of this effect is typically assessed by comparing one trained limb to one untrained limb (Carroll *et al*., 2006). Therefore, a potential contralateral effect is likely small in our study because we trained both limbs to mechanically match training. Further, our contralateral training design ruled out between participant physiological differences.

Finally, our findings are specific to the TA, in healthy young adults. We cannot rule out different adaptations in muscles with different architectures and in different populations. Furthermore, potential regional differences in muscle architecture were not assessed even though our 3D US approach captured the full fascicle length distribution within the TA. However, defining discrete regions within the continuous fascicle distribution is inherently arbitrary and statistically problematic.

## Conclusions

Collectively, we found that 8 weeks of torque-angle-time matched concentric and eccentric dorsiflexor strength training produced similar strength gains in relatively dorsiflexed ankle positions, with no distinct TA muscle architectural adaptations for either training mode. Specifically, eccentric training did not preferentially increase fascicle lengths, nor did concentric training preferentially increase pennation angle. Despite the limitation that neither architectural variable directly reflects sarcomere number, these findings challenge the assumption that contraction mode per se determines the direction of sarcomerogenesis (i.e., in series versus in parallel). Instead, the greater muscle forces and muscle work performed during eccentric training alongside compounding between-session 2D US measurement error and the absence of a control group, may partly explain the muscle architectural adaptations and variability reported in the literature.

In conclusion, our findings highlight that contraction type does not induce distinct training adaptations as training adaptations were similar following matched mechanical loads. This suggests that mechanical load drives adaptations and highlights the importance of considering mechanical loading when comparing contraction modes as eccentric contractions have an increased force capacity compared with concentric contractions when activation is matched. Yet, eccentric training performed at a submaximal load relative to its force capacity still increased strength to a similar extent as concentric training, particularly at short MTU lengths. Furthermore, because eccentric contractions require less neural drive and metabolic energy for a given force (Bigland & Lippold, 1954), eccentric training may therefore offer a useful alternative for increasing strength in individuals with impaired voluntary neural drive (e.g., arthrogenic muscle inhibition; Hopkins & Ingersoll, 2000). However, this potential application remains to be tested in relevant clinical populations.

## Acknowledgments

We thank the students Annette Hahn, Matthaios Theodoropoulos, Pauline Scholzgart, Joris Lütt, Paul Grave, Dennis Kostler and Davide Tosetti for their help with data collection.

## Data availability statement

The data will be made publicly available by the authors upon request.

## Author contributions

P.T., B.J.R. and D.H. contributed to conception and design of the study and interpretation of the data; P.T. contributed to acquisition and analysis of the data, drafted the manuscript; all authors contributed to revising the manuscript critically and approved the final version of the manuscript. All authors agree to be held accountable for all aspects of the work, those designated as authors qualify for authorship and are listed.

## Additional information Funding

This study was supported by the German Research Foundation (DFG; 565338450).

## Generative AI Statement

During the preparation of this manuscript, the authors used Google Gemini (Gemini 3 series, free tier, Google LLC) to check grammar and obtain phrasing suggestions to improve the clarity and flow of author-written text. All AI-generated suggestions were critically reviewed and edited by the authors, who take full responsibility for the accuracy and integrity of the final content.

